# Direct quantification of blood flow from speckle intensity using a stochastic differential equation-based deep learning model

**DOI:** 10.64898/2026.12.15.774326

**Authors:** Haleel Sada, Susweta Das, Soumyajit Sarkar, Hari M Varma

## Abstract

**Background:** Laser speckle-based imaging of superficial or deep tissue blood flow often requires a sufficient amount of speckle intensity data to reliably estimate the autocorrelation function that enables accurate assessment of blood flow. However, this leads to reduced temporal resolution of the imaging system. Methods: We propose a model-based learning algorithm to mitigate this trade-off. A Stochastic Differential Equation (SDE)-based model is employed to simulate speckle intensity fluctuations under varying blood flow dynamics to train a Convolutional Neural Network (CNN) to estimate blood flow directly from the raw intensity data. We tested the same using simulations, tissue-mimicking phantoms, and *in vivo* data from five human subjects comprising superficial blood flow changes during forearm occlusion and prefrontal cortical Cerebral Blood Flow (CBF) changes during postural changes tasks. Results: The proposed method provides blood flow estimate two orders of magnitude faster than the conventional autocorrelation-based analysis while achieving a Signal-to-Noise Ratio (SNR) comparable to conventional model fitting at longer time scales. Validated across simulation, phantom and *in vivo* data, it generally provides higher SNR than the conventional method at equivalent temporal resolutions. Conclusion: We propose a method to measure blood flow directly from speckle intensity via an SDE-based CNN model, significantly improving the overall temporal resolution of the speckle imaging system. Significance: Measuring blood flow directly from speckle intensity extends the utility of laser speckle imaging modalities to resolve rapid physiological dynamics at a reliable SNR.

## I. Introduction

**L**ASER speckle-based optical techniques have gained considerable attention for non-invasive monitoring of blood flow in biological tissues. Among these, Diffuse Correlation Spectroscopy (DCS) and Laser Speckle Contrast Imaging (LSCI) are widely used to monitor microvascular blood flow in deep and superficial tissues, respectively. These techniques have been validated against other modalities [1], [2] and have found applications in cerebral blood flow monitoring [3], [4],functional studies [5], [6], stroke research [7], [8], wound healing [9], [10] and disease screening [11], [12]. While laser speckle imaging methods allow continuous monitoring of dynamic physiology, capturing rapid blood flow changes remains limited by insufficient temporal resolution.

Studying blood flow dynamics requires a system with sufficient temporal resolution to effectively capture the variations in blood flow over time. The temporal resolution of the system comprises two parts namely, the data acquisition time and the data processing time. The data acquisition time (*T*_*daq*_) is the time for which raw photon counts are sampled by the system hardware. The data processing time comprises computation of the autocorrelation from the acquired raw photon counts followed by fitting to single-scattering models for LSCI [13], [14], [15] or multiple-scattering for DCS [16], [17], [18] to quantify blood flow.

To capture physiologically relevant responses, *T*_*daq*_ is typically kept from a few milliseconds to several seconds [19], [17]. Accurate estimation of blood flow requires sufficiently long acquisition times to obtain an adequate number of sampling points, as shorter acquisition durations can result in noise-induced distortions in the autocorrelation function calculated from raw photon counts. This creates a fundamental trade-off between temporal resolution and the reliability of blood flow estimates. In addition to this, these model-based approaches can be computationally demanding and produce physiologically inaccurate estimates when measurements are noisy or when the initial parameter estimates and assumed optical properties are inaccurate [20].

To address these limitations, recent studies have explored Machine Learning (ML) and deep learning methods for faster blood flow estimation in DCS and LSCI. In DCS, deep learning models have been developed to estimate BFI directly from precomputed intensity autocorrelation curves, reducing the need for repeated nonlinear fitting [21], [22]. More recent approaches have investigated data-driven algorithms for faster BFI reconstruction and efficient implementation of deep learning models [23]. In LSCI, ML methods have also been used to estimate blood flow from speckle measurements [24], while deep learning approaches using speckle patterns have been explored for classification tasks such as stroke detection [25]. Despite these advances, approaches based on precomputed correlation functions or speckle contrast still depend on the quality of these derived measures from the raw speckle intensity, which can deteriorate at short acquisition times. Directly processing raw intensity time series may offer an alternative by allowing the model to learn temporal features from the measured signals without explicitly calculating the autocorrelation function.

Recently, we introduced a Stochastic Differential Equation (SDE) model to simulate speckle intensity for both superficial and deep tissue, as encountered in laser speckle contrast imaging and diffuse correlation spectroscopy [26], [27]. This model generates speckle intensity whose autocorrelation and probability density function match the known exponential and gamma functions, respectively, and has been experimentally realized in a phantom using a piezoelectric transducer [28]. Because speckle intensity is inherently non-Gaussian, it cannot be completely described by autocorrelation alone, prompting several studies to explore higher-order moments to recover blood flow information beyond simple autocorrelation [29], [30]. These observations motivate recovering blood flow directly from speckle intensity rather than relying on autocorrelation estimates. We address this problem by deploying the SDE model to train a Convolutional Neural Network (CNN) for direct blood flow estimation.

In this work, we present a machine learning framework for directly estimating blood flow from the raw intensity data acquired at *T*_*daq*_ = 2 ms which is shorter than the commonly used acquisition durations, without explicitly computing the intensity autocorrelation function as an intermediate step. We employ an SDE-based on the Cox-Ingersoll-Ross (CIR) model [31] to generate the temporal intensity fluctuations corresponding to physiologically realistic blood flow parameters to train a CNN model. It is subsequently validated using numerical simulations, tissue phantom experiments, and *in vivo* human studies to estimate tissue blood flow for forearm occlusion task and Cerebral Blood Flow (CBF) during stand-to-supine postural task under different acquisition durations. Comparison with conventional autocorrelation-based blood flow estimation shows a five fold increase in SNR by our proposed approach even at the shortest acquisition time of 2 ms thereby improving the overall temporal resolution of the system. This demonstrates the potential of our proposed method to estimate blood flow from a smaller time samples of speckle intensity with a reduced trade-off between temporal resolution and SNR.

## II. Materials and Methods

### A. Brief theory of SDE for speckle simulation

We briefly describe the theory behind SDE-based speckle intensity models; a detailed account can be found in our previous publications [26], [27]. The speckle intensity, *I*, can be modeled using the CIR process, given by

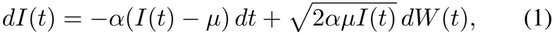

where *α* controls the rate of decorrelation, *µ* is the mean intensity, and *dW* (*t*) denotes the Wiener process defined as 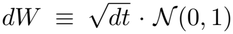 where *N* (0, 1) is a standard normal distribution and *dt* is the time step. The coefficients in Eq.1 are selected based on the Fokker–Planck equation such that the speckle intensity follows a negative exponential distribution, and its temporal autocorrelation is given by *g*_2_(*τ*) = *e*^*−*2*ατ*^. Here 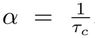, where *τ*_*c*_ is the decorrelation time, and is proportional to blood flow. By varying *α*, we can simulate different flow rates.

For deep tissue blood flow, a complex autocorrelation is used for the generation of the speckles instead of simple exponential decay. Any complex exponential function (such as 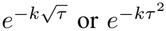 or its combinations) can be approximated as a finite weighted sum of exponentials [32], as given by 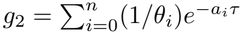. where *a*_*i*_ is the co-efficient of the fit proportional to the blood flow, *θ*_*i*_ is the scaling factor and *n* is the number of terms. We generate *I*(*t*) corresponding to auto-correlation 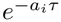 weighted by 1*/θ*_*i*_ and their summation results in the final speckle intensity with a gamma distribution.

To solve Eq.1 for *I* we use the Milstein’s scheme [26], which gives

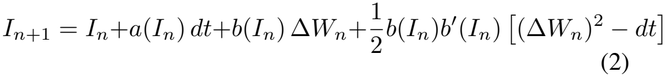

Here *a* = *α*(*I*_*i*−1_ − *µ*), *b*^2^ = 2*αµI*_*i*−1_ and *b*′ is the first order time derivative of *b*. We begin with *I* = *I*_0_ and then compute the *I*_*n*_ at each time index *n* by incrementing time *t* in steps of *dt*.

### B. CNN Model

A one-dimensional CNN has been employed to estimate the flow directly from the simulated speckle intensity signal *I*(*t*). The network consists of four convolutional blocks, each made up of a Conv1D layer with ReLU activation followed by a MaxPooling1D layer for downsampling. The convolutional layers use a kernel size of 5 and have 256, 512, 1024, and 512 filters, respectively, so that the number of feature maps increases in the middle of the network before being reduced again. The pooling sizes of the four blocks are 2, 2, 4, and 2, which progressively compress the temporal dimension while retaining the most salient features. The resulting feature maps are flattened and passed through a dropout layer (rate 0.2) to a fully connected head composed of two dense layers with 512 and 128 neurons, both with ReLU activation. A second dropout layer (rate 0.5) is applied after the 128-neuron layer to mitigate overfitting. Finally, a single output neuron with linear activation yields the predicted parameter value. The network is trained using the mean squared error (MSE) loss function and the Adam optimizer [33].

### C. Training Dataset generation

The dataset for training the CNN model is generated using the SDE-based speckle simulation framework explained in section II-A. By varying *α*, Eq. 2 numerically generates speckle intensity as a function of discrete time intervals, mimicking real experimental LSCI or DCS measurements for different flow values. This allows for the creation of diverse and realistic training data across a wide range of flow conditions.

The speckle intensities *I*(*t*) were generated for a discrete time interval from *t*_*min*_ to *t*_*max*_ with time step *dt* resulting in an array of *N* data points given as *N* = *T*_*daq*_*/dt*, where *T*_*daq*_ = *t*_*max*_ *−* *t*_*min*_. Next, *m* independent realizations of *I* corresponding to *F* distinct number of flow rates, or *α* values, were generated, resulting in a comprehensive dataset *I* with dimensions ((*m × F*) *× N*).

In order to tailor the model for lower *T*_*daq*_, we adopt the following three distinct datasets for training. We generate three sets of data from the main dataset [*I*]_(*m×F*)*×N*_ where *t*_*min*_ = 0, *t*_*max*_ = 1 *s* resulting in *T*_*daq*_ = 1 *s*. The first set consists of 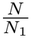 subsets, each with dimensions ((*m × F*) *× N*_1_), where *N*_1_ is chosen to be 2000. Similarly, the second set contains ^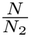^ subsets with dimensions ((*m×F*)*×N*_2_), with *N*_2_ = 5000. The third set includes 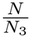 subsets of dimensions ((*m × F*) *× N*_3_), with *N*_3_ = 10, 000. In addition to this, the original input data of length *N*_*i*_ is reshaped into 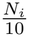 before feeding into the model to optimize the learning process and ensure effective extraction of relevant features. Finally, each dataset is normalized using a MinMaxScaler for faster and more efficient training.

For every realization, the autocorrelation of the simulated speckle intensities *I* is computed and validated against the corresponding flow rate to ensure consistency. This process is applied to both the LSCI and DCS data. The parameters used for training are summarized in Table I. The time step, *dt*, is chosen based on practical hardware limitations. In LSCI 10^*−*5^ s is chosen while for DCS, *dt* = 10^*−*8^ s is chosen based on the typical minimum time delay required to effectively capture the temporal decay of the autocorrelation for physiologically observed blood flow rates.

**TABLE I.** Training parameters.

| **Modality** | ***dt*** | **Data acquisition time** |  |  | **Flow range (F)** |
|  |  | *T*<sup>1</sup><sub>*daq*</sub><br>= *N*<sub>1</sub> × *dt* | *T*<sup>2</sup><sub>*daq*</sub><br>= *N*<sub>2</sub> × *dt* | *T*<sup>3</sup><sub>*daq*</sub><br>= *N*<sub>3</sub> × *dt* |  |
|---|---|---|---|---|---|
| LSCI | 10<sup>−5</sup> s | 2 × 10<sup>−2</sup> s | 5 × 10<sup>−2</sup> s | 10 × 10<sup>−2</sup> s | 10<sup>−5</sup> − 10<sup>−3</sup> s |
| DCS | 10<sup>−8</sup> s | 2 × 10<sup>−6</sup> s | 5 × 10<sup>−6</sup> s | 10 × 10<sup>−6</sup> s | (0.5 − 500) × 10<sup>−9</sup> cm<sup>2</sup>s<sup>−1</sup> |

Therefore, in essence we partition the full 1 s dataset into smaller subsets of shorter time durations. These subsets are then used to train a machine learning algorithm to retrieve the flow rate for shorter *T*_*daq*_. For testing the LSCI and DCS models, experimental datasets are acquired with range *t*_*min*_ = 0 s to *t*_*max*_ = 1 s and *dt* = 10^*−*6^ s which gives *N* = 10^6^ data points. This dense data set is then converted to three sets as explained earlier with sizes *N*_1_, *N*_2_ and *N*_3_ resulting in *T*_*daq*_ = 2 ms, 5 ms and 10 ms respectively.

### D. Experiment details

#### 1) Setup

The experimental setup for LSCI and DCS in order to validate the SDE-CNN model is shown in Fig. 2.

**Fig. 1.**
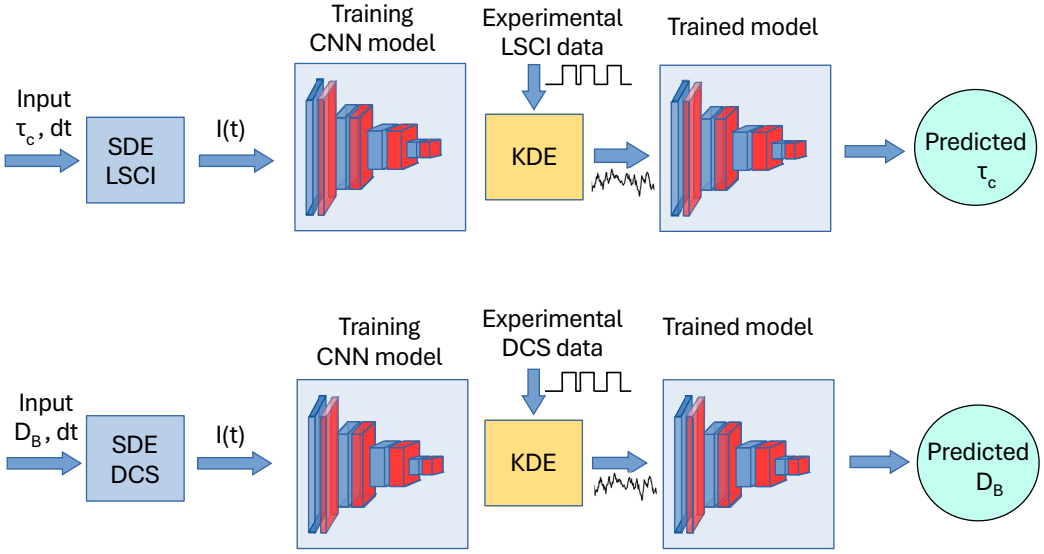
Schematic of the CNN architecture : Flowchart illustrating data preparation and machine learning workflow for both DCS and LSCI modalities. Raw intensity data generated using an SDE framework is used to train the DCS and LSCI CNN models. For testing, experimental raw speckle intensity data are converted from discrete to continuous distributions using Kernel Density Estimation (KDE) before passing on to the trained models to predict blood flow.

**Fig. 2.**
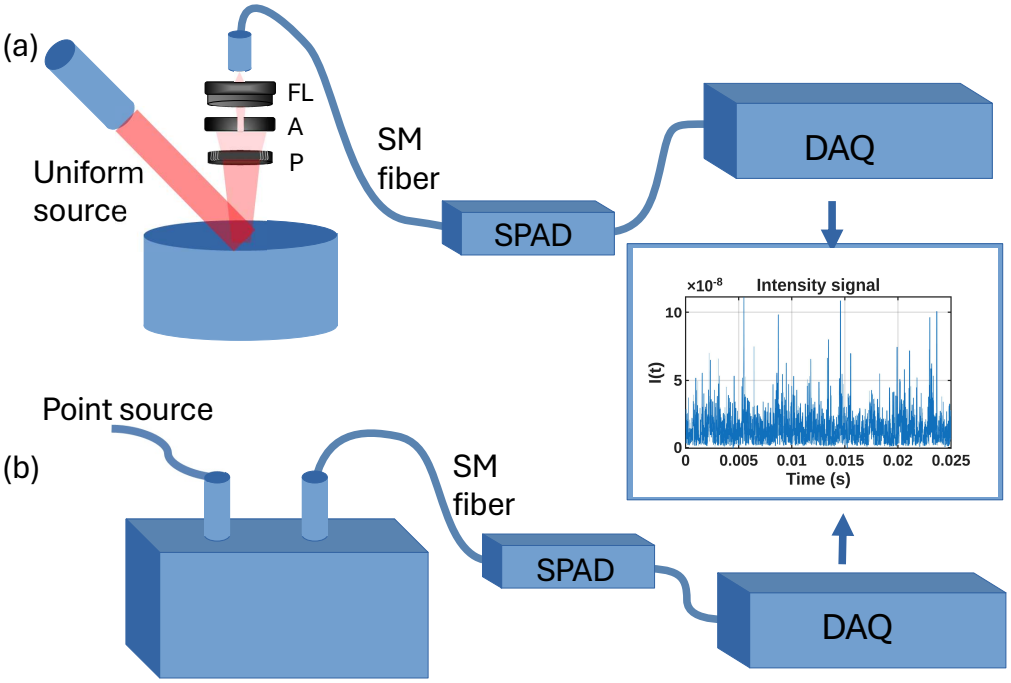
Schematic of the experimental setup : (a) The LSCI setup includes a laser source for uniform illumination. The backscattered light from the sample are passed through a polariser (P), an aperture (A) and finally a focusing lens (FL) to focus onto a single-mode (SM) fiber. A Single Photon Avalanche Diode detector (SPAD) and Data Acquisition (DAQ) system are integrated into the setup for photon detection and sampling the raw speckle intensity. (b) The DCS system comprises a coherent laser source for point-like illumination on the sample surface via a multimode fiber. The diffusely scattered light is collected at a certain source-detector separation from the sample surface via a SM fiber and sent to a SPAD detector and DAQ system.

For LSCI, the sample surface was uniformly illuminated by a 785 nm continuous-wave laser source (Thorlabs). The scattered light was focussed by a combination of focusing lens and aperture onto a single-mode fiber connected to a Single Photon Avalanche Diode (SPAD) detector (Excellitas) and processed using a data acquisition unit (National Instruments). As opposed to the conventional LSCI setups where array detectors like CMOS cameras are used to sample from multiple pixels simultaneously which results in an image, we employed single pixel sampling. This resulted in sampling at a higher temporal resolution than cameras and also ensure the detector noise contribution remains the same in both LSCI and DCS data.

For DCS experiments, the uniform illumination was replaced by a point source illumination and delivered to the surface being probed via a multi-mode fiber. The diffused scattered light from the sample/tissue was collected from the surface by a single mode fiber placed at a distance of 1.5 cm from the source fiber. The raw speckle intensity obtained was used as input to the SDE-CNN model for testing while the autocorrelations obtained from the intensity data were fitted to the corresponding LSCI or DCS model to obtain the Blood Flow indices (BFIs) via the conventional approach to compare against.

All experiments in this study were carried out on a workstation running Microsoft Windows 10 Pro, equipped with an Intel® CoreTM i7 6700 CPU @ 3.40.GHz (4 cores, 8 threads) and 32.GB of RAM.

#### 2) Phantom study

Experimental data was collected from phantom and human subjects using the above setup to validate the SDE-CNN model.

Tissue-mimicking phantoms composed of aqueous solution of intralipid (8 mL Intralipid in 200 mL water) and intralipid-glycerol solutions (1:1 by volume) were used to simulate two different flows states, i.e. two *τ*_*c*_ values for LSCI or alternatively two *D*_*B*_ values for DCS.

Data corresponding to no flow condition were acquired for each sample for an *T*_*daq*_ of 1 s. The data was next binned to *dt* = 10^*−*6^ s resulting in *N* = 10^6^ data points. This dense dataset was then splitted into sets of size *N*_1_, *N*_2_ and *N*_3_, as mentioned in section II-C, resulting in datasets of *T*_*daq*_ = 2 ms, 5 ms and 10 ms respectively.

#### 3) Human studies

A group of 5 healthy subjects in the age group of 18-40 years participated in both the human studies. For LSCI data acquisition, subjects underwent forearm occlusion task wherein a pressure cuff was applied to the left forearm of all subjects. Data acquisition started with a resting baseline period of 40 s followed by the application of cuff for a duration of 30 s and then release.

For DCS data acquisition, subjects underwent postural changes from standing to supine position. The DCS probe was placed on the left prefrontal cortex or Fp1 region to record the cerebral blood flow changes in the underlying cortical region, as shown in Fig. 3.

**Fig. 3.**
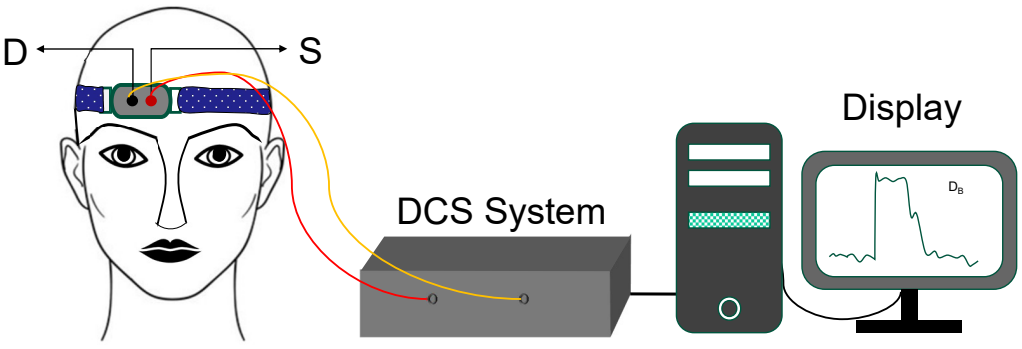
Probe position for the postural change task : The DCS probe containing the source (S) and detector (D) fibers is positioned on the prefrontal region at an SD separation of 1.5 cm. The probe connects to the DCS system which comprises the laser source, SPAD, and the DAQ unit, while blood flow changes are monitored in real time on the display during the task protocol.

The above mentioned experimental procedures were approved by the Institutional Ethics Committee (IEC) of Indian Institute of Technology Bombay under protocol number IITB-IEC/2024/10 and was conducted in accordance with the principles of the Declaration of Helsinki. Written informed consent was obtained from all participants prior to their enrollment. Exclusion criteria included a history of stroke, neurodegenerative disorders and neurological conditions such as epilepsy or recurrent migraine and any musculoskeletal weakness in the upper limb.

### E. Data Analysis

A key challenge in testing arises from the difference in data type between the simulated and experimental datasets. The *I*(*t*) generated using SDE (Eq.1) is continuous (though evaluated numerically at discrete time points), while the experimental data consists of discrete photon counts. Therefore a model trained over continuous data but tested on a discrete data might lead to inaccuracies given such a discrepancy in the distributions of the datasets [34]. To mitigate this issue, we applied a conversion technique based on Kernel Density Estimation (KDE) [35], a standard approach used in Fluorescence Correlation Spectroscopy [36]. KDE converts discrete photon-count events in a raw time series into a smoothed estimate of the photon intensity over time.

For photon arrival times *t*_1_, *t*_2_, …, *t*_*N*_, the general KDE is

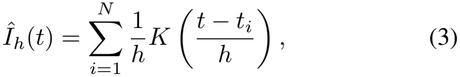

where *t*_*i*_ is the observed photon arrival time, *K* is the Gaussian kernel function, *h* is the bandwidth controlling the degree of smoothing and *Î*_*h*_(*t*) is the smoothed photon count after weighting the raw photon counts by the kernel function at time *t*.

In our approach the experimental photon counts, which were initially binned into time intervals of *dt*, were transformed with KDE with a Gaussian kernel of bandwidth 10^*−*5^ s. The bandwidth *h* in the kernel density estimator is chosen according to Scott’s rule, *h* = (4*σ*^5^*/*3*n*)^1*/*5^, where *σ* is the standard deviation of the sample dataset and *n* the sample size [35]. This process smoothens the discrete photon count data, making it more comparable with the continuous SDE-generated intensity data. After conversion, the data was segmented into chunks of size *N*_1_, *N*_2_, and *N*_3_ for testing at different temporal resolutions.

The resulting *I*(*t*) was used to determine the normalised electric field intensity autocorrelation function or *g*_2_(*τ*). The normalised electric field autocorrelation function or *g*_1_(*τ*) was determined using the Siegert’s relation - *g*_2_(*τ*) = 1+*β* |*g*_1_(*τ*) |^2^, where *β* is the coherence factor determined by the detection optics. In case of LSCI, the autocorrelation was fitted to a single exponential model [37] given as

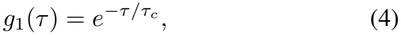

where *τ* is the delay time and *τ*_*c*_ corresponds to the flow.

For DCS, the unnormalised autocorrelation, *G*_1_(*τ*), was fitted to the analytical solution of the Correlation Diffusion Equation (CDE) for a semi-infinite homogeneous medium to estimate the BFI, defined as *αD*_*B*_ [16]. The CDE is given by

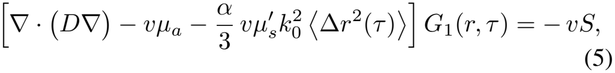

where *D* is the photon diffusion coefficient, *v* is the speed of light in the medium, *µ*_*a*_ and 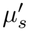 are the absorption and reduced scattering coefficients respectively, *k*_0_ = 2*π/λ* is the wave vector where *λ* = 785 nm, and ⟨ Δ*r*^2^(*τ*) ⟩ represents the mean square displacement of the scattering particles. For both phantom and human experiments, optical properties were fixed at *µ*_*a*_ = 0.1 cm^*−*1^ and 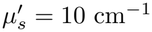 as determined by an in-house developed time domain near-infrared spectroscopy system. The Brownian diffusion model, ⟨ Δ*r*^2^(*τ*) ⟩ = 6*D*_*B*_*τ*, was assumed for the motion of scatterers (red blood cells), where *D*_*B*_ is the effective diffusion coefficient and related to the speed of flow of the scatterers.

All flow estimates were normalized with respect to their baseline values to obtain relative flow, rF, given as

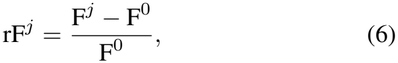

where F^j^ is the flow corresponding to the j^*th*^ time stamp and F^0^ is the mean flow corresponding to the baseline condition, where F = 1/*τ*_*c*_ for LSCI and F = *D*_*B*_ for DCS. The baseline condition corresponds to the rF values obtained from the intralipid-glycerol solution in phantom experiments, the initial resting phase prior to cuff application in the forearm occlusion task and the standing position during the postural change task.

Flow values obtained using the SDE-CNN model were similarly transformed to relative flow and compared against those obtained using autocorrelation (AC). The flow values obtained from *T*_*daq*_ = 1 s data was considered as the ground truth for the respective experiment.

In order to compare the flows obtained using SDE-CNN model versus the same using AC against the ground truth, two metrics were used in the study. The first is the coefficient of variation *c*_*var*_, given as

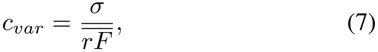

where 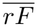 is the mean and *σ* the standard deviation of the rF values corresponding to the perturbed state. This perturbed state corresponds to the rF values obtained from the intralipid solution in phantom experiments, the cuffed condition during the forearm occlusion task and the supine position during the postural change task.

The second metric is the signal-to-noise ratio of the measured flow values or SNR which is defined as

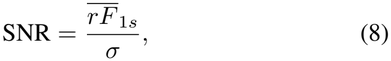

where 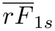 corresponds to the 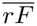 obtained from the 1 s data via the conventional AC-based analysis, which is taken as the ground truth.

Lower the value of *c*_*var*_ and higher the value of SNR indicates greater distinguishability power of the corresponding model between baseline and perturbed conditions.

## III. Results

Flows obtained using the SDE-CNN model and AC for *T*_*daq*_= 2 ms, 5 ms and 10 ms, are discussed in this section. A comparison of the coefficient of variation and SNR obtained for each *T*_*daq*_ have been summarised in Tables II and III respectively.

**TABLE II.**
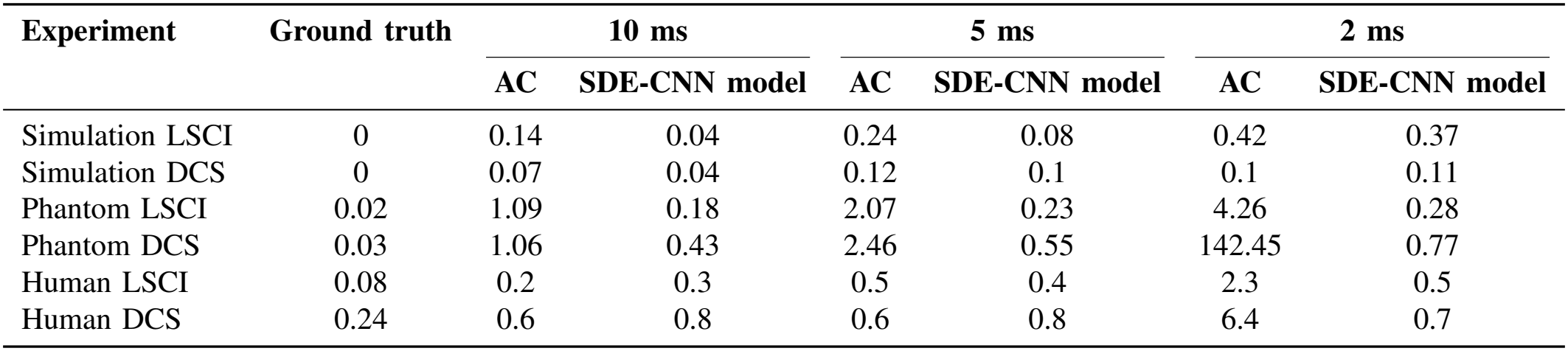
Comparison of coefficient of variation (*c*_*var*_) for different Data Acquisition times (*T*_*daq*_)

**TABLE III.** SNR obtained for different Data Acquisition times (*T*_*daq*_)

| **Experiment** | **Ground truth** | **10 ms** |  | **5 ms** |  | **2 ms** |  |
|  |  | **AC** | **SDE-CNN model** | **AC** | **SDE-CNN model** | **AC** | **SDE-CNN model** |
|---|---|---|---|---|---|---|---|
| Simulation LSCI | ∞ | 7.79 | 34.88 | 5.07 | 20.27 | 3.08 | 11.01 |
| Simulation DCS | ∞ | 13.18 | 24.66 | 8.27 | 9.64 | 9.44 | 9.58 |
| Phantom LSCI | 40.28 | 2.37 | 19.26 | 2.42 | 22.66 | 1.79 | 30.99 |
| Phantom DCS | 33.27 | 2.28 | 25.12 | 2.44 | 10.94 | 2.78 | 8.64 |
| Human LSCI | 13.13 | 6.71 | 4.47 | 2.81 | 5.06 | 1.52 | 4.33 |
| Human DCS | 4.1 | 1.91 | 4.61 | 2.34 | 3.76 | 1.87 | 4.11 |

### A. Simulation results

Speckle intensities corresponding to *τ*_*c*_ = 10^−4^ s and 10^−3^ s (LSCI) and *D*_*B*_ = 2 × 10^−8^ cm^2^s^−1^ and 2 × 10^−7^ cm^2^s^−1^ (DCS) were generated using the CIR model as described in Section II-A. rF values corresponding to *T*_*daq*_ = 2, 5, and 10 ms were estimated using AC (left panel) and the SDE-CNN model (right panel) and compared against the ground truth derived from the initial *τ*_*c*_ and *D*_*B*_ parameters (Figs. 4 and 5). Across both LSCI and DCS, flows estimated using SDE-CNN show substantially lower fluctuations than those obtained using AC. However, in LSCI, SDE-CNN shows an offset from the ground truth that progressively decreases at longer *T*_*daq*_ values. In contrast, this discrepancy is minimal in DCS, where both models closely match the ground truth across all *T*_*daq*_.

**Fig. 4.**
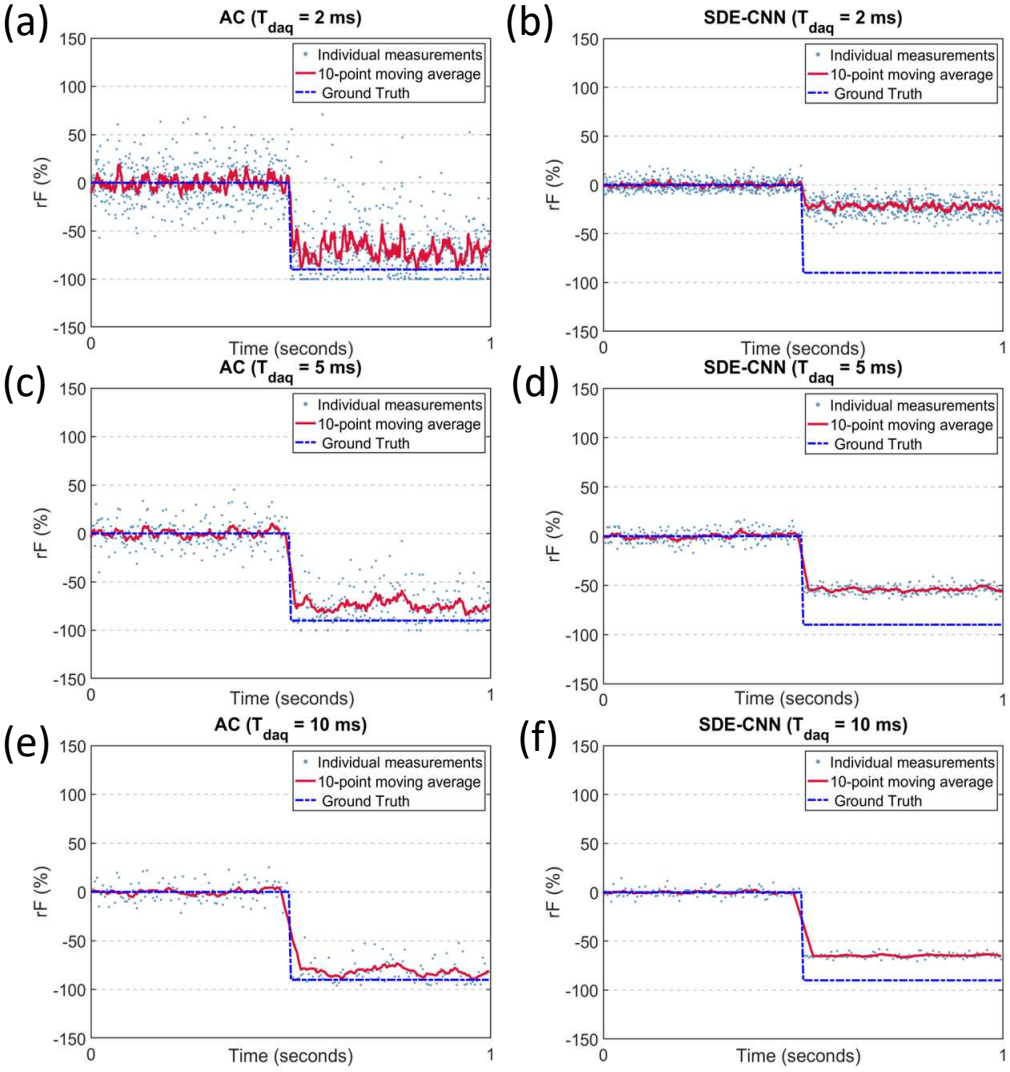
Simulation results of LSCI: Relative flow values (*rF*) obtained from AC (left panel) and SDE-CNN model (right panel) for *T*_*daq*_ = 2 ms - (a) and (b), 5 ms - (c) and (d) and 10 ms - (e) and (f). The scatter plot indicates the individual flow values while the solid red line indicates a moving average of 100 applied to the same. The dot-dash line indicates the ground truth which is the flow obtained using AC for *T*_*daq*_ = 1 s.

**Fig. 5.**
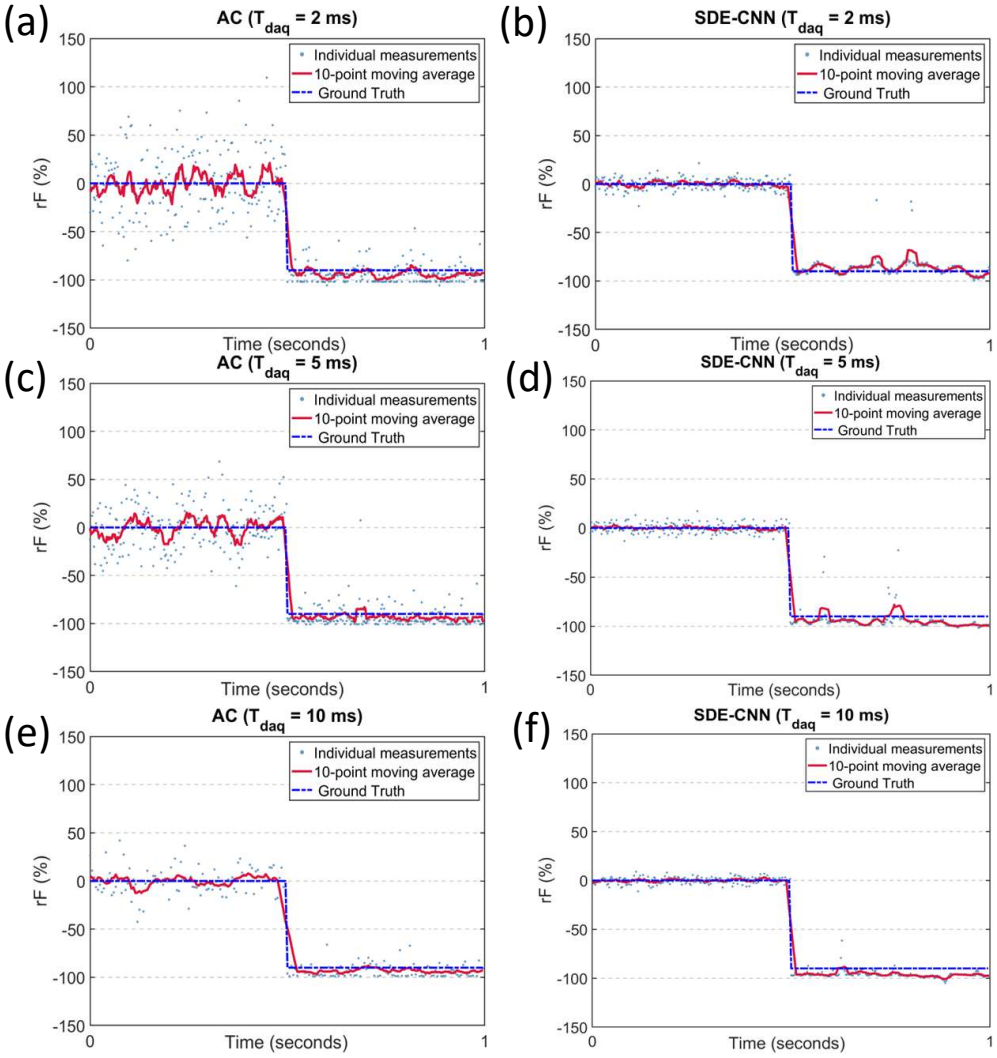
Simulation results for DCS: Relative flow values (*rF*) obtained from AC (left panel) and SDE-CNN model (right panel) for *T*_*daq*_ = 2 ms - (a) and (b), 5 ms - (c) and (d) and 10 ms - (e) and (f). The scatter plot indicates the individual flow values while the solid red line indicates a moving average of 100 applied to the same. The dot-dash line indicates the ground truth which is the flow obtained using AC for *T*_*daq*_ = 1 s.

### B. Phantom results

Fig. 6 shows the flow results obtained for the phantoms using LSCI. The relative flows predicted using the SDE-CNN model (right panel) show consistent lower variance than those obtained using AC (left panel). However, both show a significant deviation in 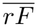 from the ground truth (blue dot-dash line) especially at *T*_*daq*_ = 2 ms (Fig. 6(a) and (b)).

**Fig. 6.**
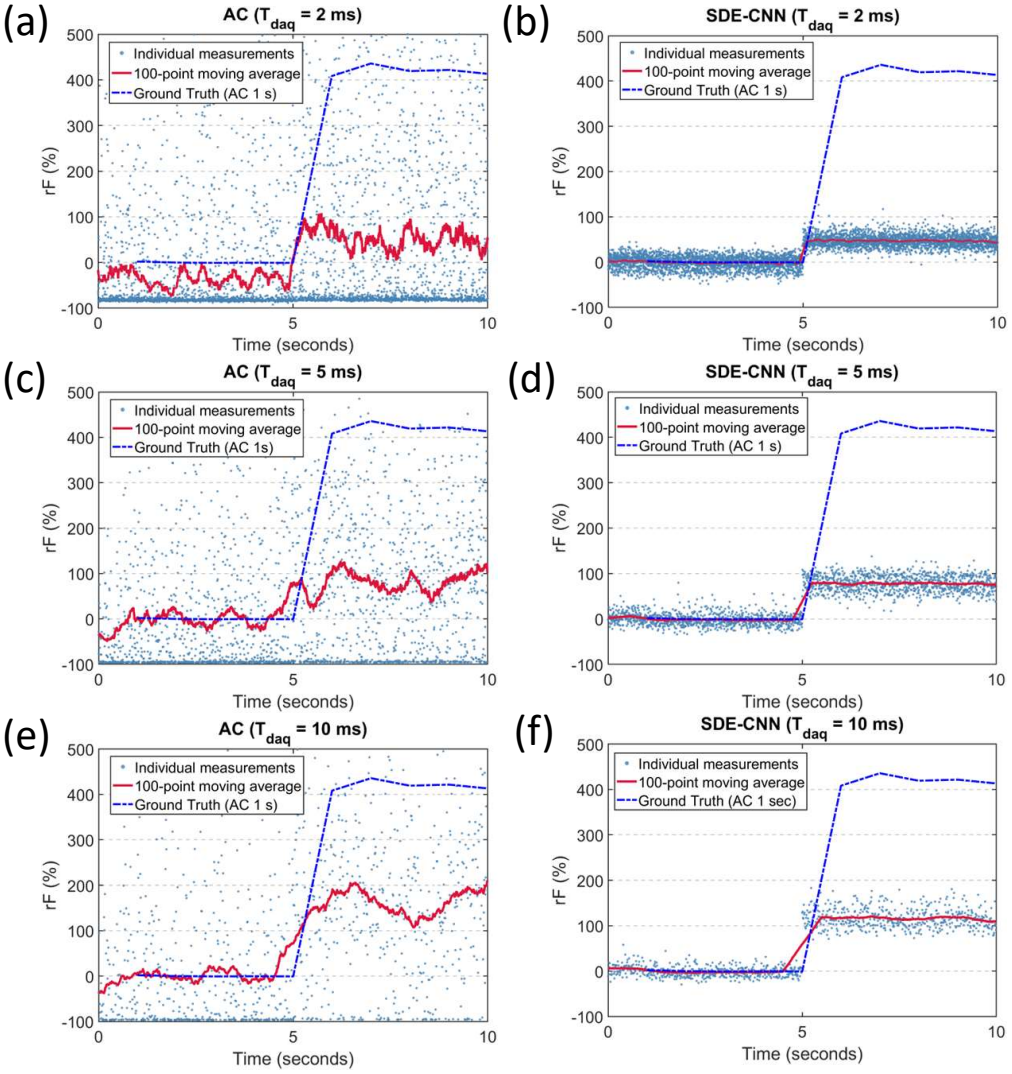
Flow results in phantom using LSCI: Relative flow values (*rF*) obtained from AC (left panel) and SDE-CNN model (right panel) for *T*_*daq*_ = 2 ms - (a) and (b), 5 ms - (c) and (d) and 10 ms - (e) and (f). The scatter plot indicates the individual flow values while the solid red line indicated a moving average of 100 applied to the same. The dot-dash line indicates the ground truth which is the flow obtained using AC for *T*_*daq*_ = 1 s.

Fig. 7 shows the relative flows obtained via DCS, where a similar trend between the SDE-CNN model and AC is seen. From Table II and III, it is seen that the SDE-CNN model shows a lower *c*_*var*_ of 0.28(LSCI) and 0.77(DCS) and a higher SNR of 30.99(LSCI) and 8.64(DCS), than their AC-derived counterpart at the lowest *T*_*daq*_ of 2 ms. Therefore, the SDE-CNN model is seen to successfully predict distinct flow values at the shortest data acquisition time, where conventional AC fails to differentiate them.

**Fig. 7.**
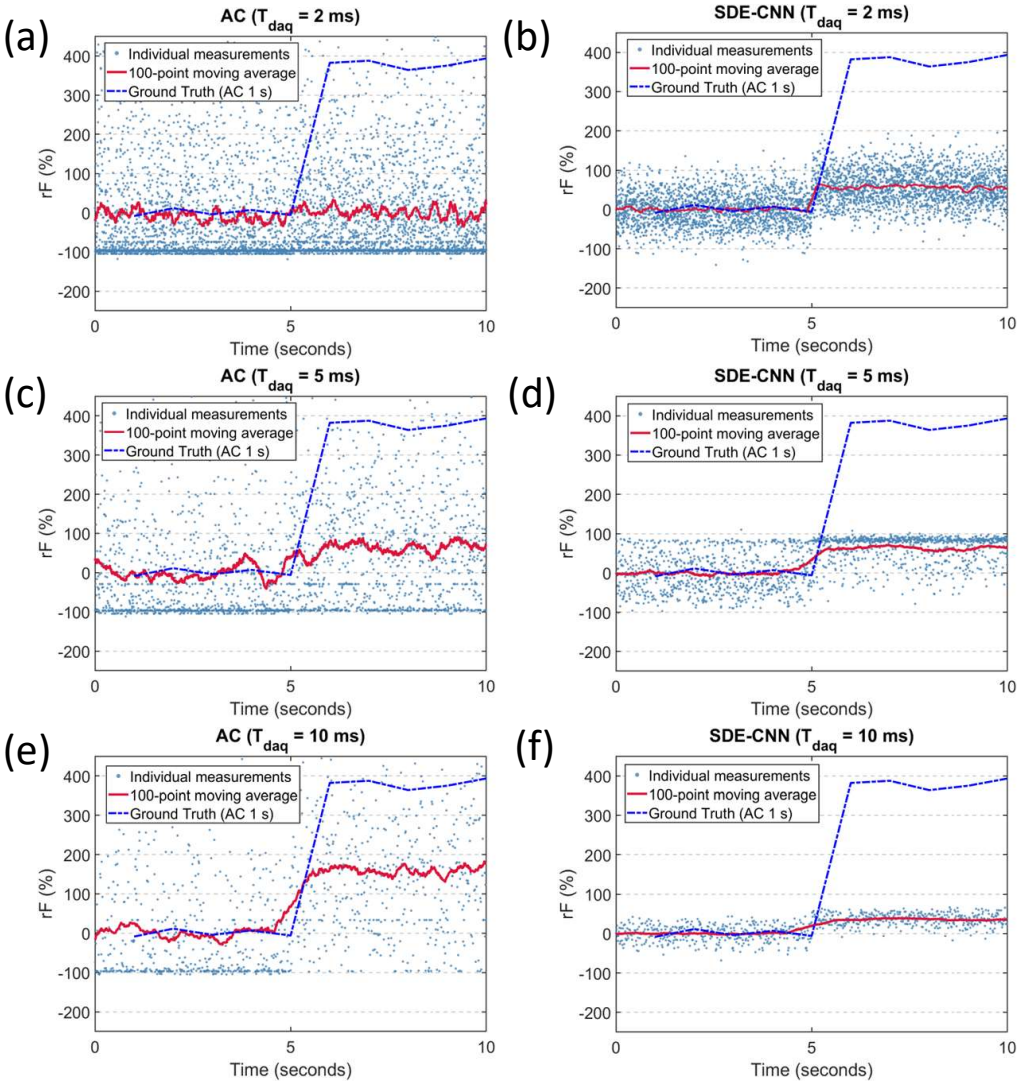
Flow results in phantom using DCS: Relative flow results obtained from AC (left panel) and ML (right panel) corresponding to *T*_*daq*_ = 2 ms - (a) and (b), 5 ms - (c) and (d) and 10 ms - (e) and (f). The scatter plot indicates the individual flow values while the solid red line indicated a moving average of 100 applied to the same. The dot-dash line indicates the ground truth which is the flow obtained using AC for *T*_*daq*_ = 1 s.

### C. Human study results

#### 1) Superficial blood flow measurements using LSCI

Fig. 8(a) to (f) are the representative blood flow plots for a single subject during the forearm occlusion task. Consistent decrease in blood flow from the baseline level is seen during the cuffed condition using both the SDE-CNN and the AC models across all *T*_*daq*_ values. While a certain difference in the flows obtained using the SDE-CNN model and the ground truth is seen, the variability in the values is lower than that of AC. This reduced variability holds across all five subjects, as shown in Fig. 8(g), where the variance in the relative flow values remains lower than the ones derived using AC at *T*_*daq*_ = 2 ms and 5 ms. Consequently, the *c*_*var*_ is lower and the SNR higher in the SDE-CNN model, as seen in Table II and III respectively. At *T*_*daq*_ = 10 ms, flow estimates from both models converge toward the ground truth value.

**Fig. 8.**
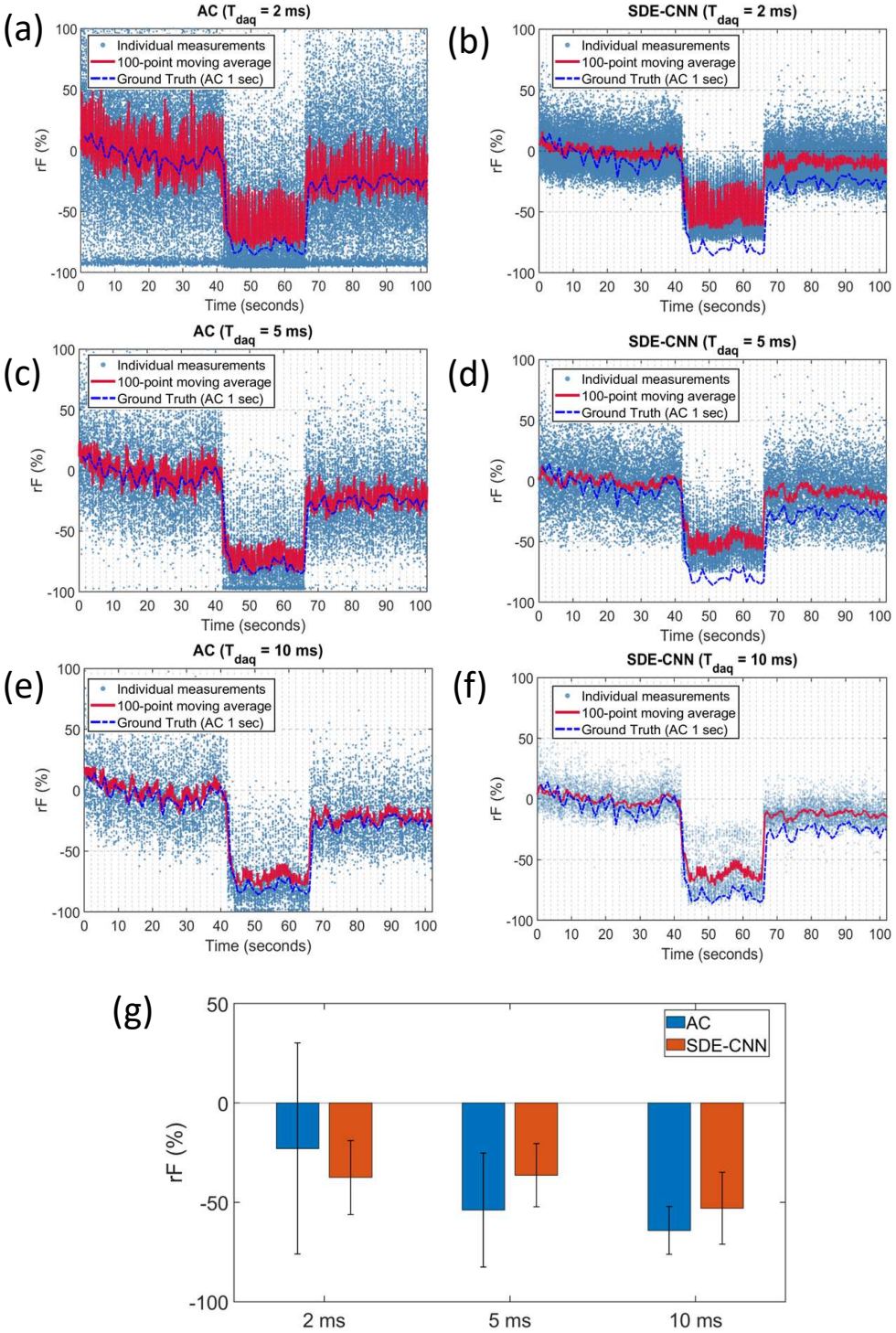
Results of human forearm occlusion task: Relative flow results corresponding to one subject obtained from AC (left panel) and ML (right panel) corresponding to *T*_*daq*_ = 2 ms - (a) and (b), 5 ms - (c) and (d) and 10 ms - (e) and (f). The scatter plot indicates the individual flow values while the solid red line indicated a moving average of 100 applied to the same. The dot-dash line indicates the ground truth which is the AC-derived flow value obtained corresponding to *T*_*daq*_ = 1 s. (g) the combined change observed across all five subjects from AC (blue) versus ML (orange).

#### 2) Deep-tissue blood flow measurements using DCS

Fig. 9(a)–(f) show representative blood flow plots obtained for a single subject during the postural change task from standing to supine position. Flows obtained using both the SDE-CNN model and AC show a consistent increase in blood flow across all *T*_*daq*_ values during this transition. Consistent with previous experiments, the SDE-CNN model shows lower variability in flow values than AC, albeit with a smaller mean difference between the two positions. Nevertheless, at *T*_*daq*_ = 2 ms, this reduced variability enables a clear distinction between standing and supine positions in contrast to the flows derived using AC which show little separation. These improvements are confirmed at *T*_*daq*_ = 2 ms by a lower *c*_*var*_ and higher SNR in Tables II and III, respectively.

**Fig. 9.**
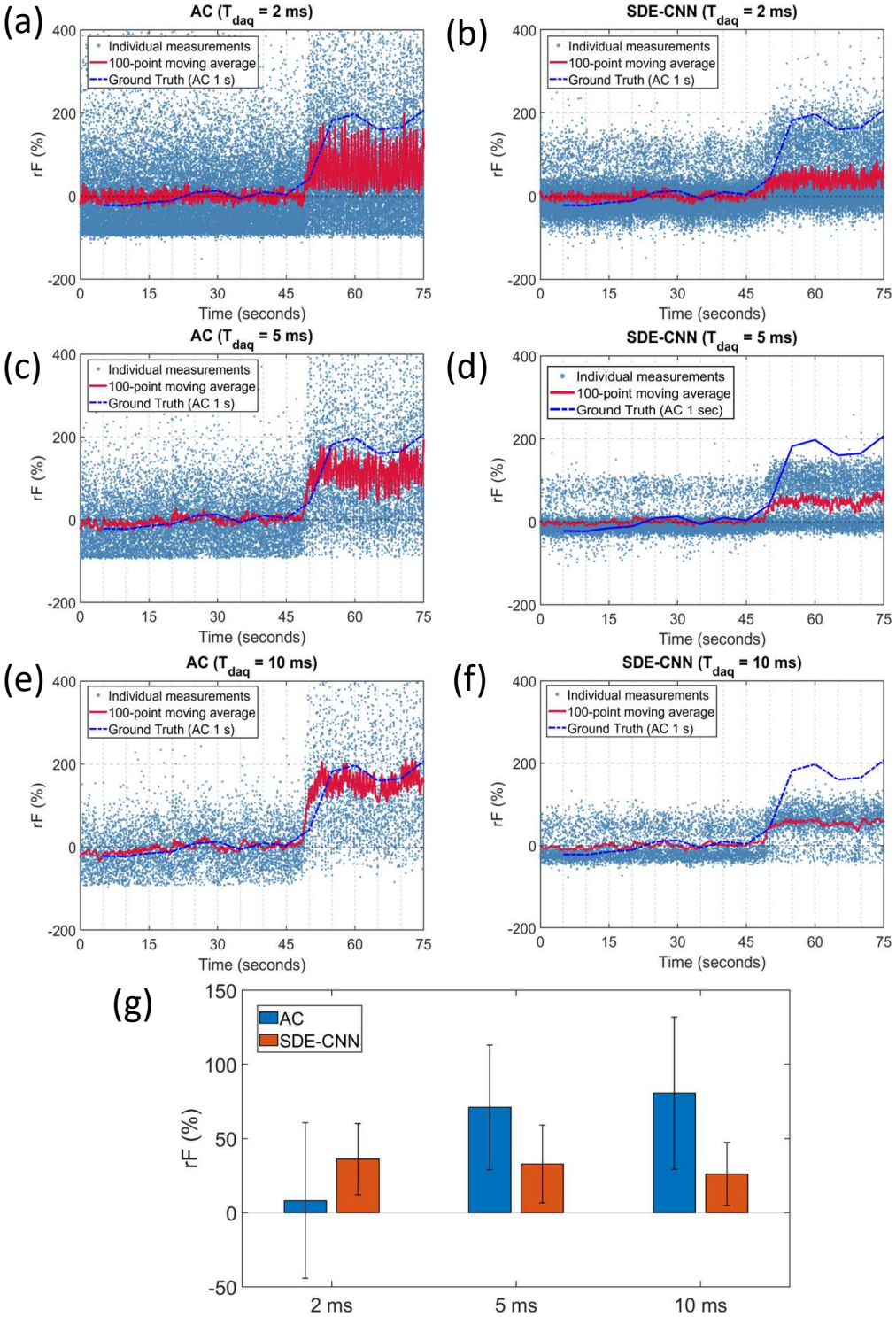
Results of human postural change task: Relative flow results corresponding to one subject obtained from AC (left panel) and ML (right panel) corresponding to *T*_*daq*_ = 2 ms - (a) and (b), 5 ms - (c) and (d) and 10 ms - (e) and (f). The scatter plot indicates the individual flow values while the solid red line indicates a moving average of 100 applied to the same. The dot-dash line indicates the ground truth which is the flow value obtained using AC for *T*_*daq*_ = 1 s. (g) the combined change observed across all five subjects from AC (blue) versus ML (orange).

## IV. Discussion

The primary motivation of this work was to address the trade-off between temporal resolution and SNR in laser speckle-based imaging modalities like LSCI and DCS, which limits their ability to capture rapid changes in blood flow. We developed a deep learning-based approach to estimate flow directly from raw speckle intensity measurements and evaluated its performance using both tissue phantom experiments and *in vivo* human measurements. The results demonstrate that the model can distinguish between different physiological flow conditions even at *T*_*daq*_ as low as 2 ms, highlighting its potential for blood flow monitoring at higher temporal resolutions.

Building on our recent SDE-based model for speckle intensity, we use this formulation to generate simulated training data and combine it with a CNN to develop a robust model. The speckle intensities were generated corresponding to a wide range of blood flow values observed experimentally, enabling the CNN to learn directly from raw speckle intensity time series. In the phantom experiments, the model successfully distinguished between two flow conditions, with the difference remaining detectable even at a *T*_*daq*_ of 2 ms. In the human cuff-occlusion experiments, the model maintained a high SNR in the estimated flow changes across all subjects at lower *T*_*daq*_. Similarly, in the postural-change experiments, the model maintained a higher SNR at the shortest *T*_*daq*_ of 2 ms across all subjects. AC is expected to yield poor results at lower *T*_*daq*_ values as the time duration is insufficient to capture the full temporal decay of the autocorrelation. This leads to noisy flow estimates thus reducing the contrast between various flow conditions. Consequently, a possible reason as to why the SDE-CNN model outperforms AC at lower *T*_*daq*_ values is it’s sole dependence on the raw intensity rather than its autocorrelation. These findings suggest that the proposed approach could push the overall temporal resolution of both LSCI and DCS, which would make them valuable for applications requiring the detection of rapid changes in microvascular perfusion [37], [38]. However, the predicted flow values still differed substantially from the ground truth—a discrepancy also observed in the AC-based estimates. For the SDE-CNN model, this bias likely stems from the underlying SDE formulation. Since SDE models are mean-reverting process, the sample mean intensity converges to the initial parameter *µ* only in the asymptotic limit (*t → ∞*). Since the network is trained on truncated temporal windows rather than the full time series, the local sample mean deviates from *µ*, which could account for the offset between the flows estimated using SDE-CNN and the ground truth.

Overall, this study demonstrates the potential of an SDE-based deep learning model trained on raw intensity data to improve the temporal resolution of laser speckle-based imaging modalities. By bypassing explicit autocorrelation computation, the approach enables the estimation of flow changes from short-duration measurements that may be challenging for conventional autocorrelation-based methods. Validation using phantom and *in vivo* human data supports its potential under different experimental conditions including superficial to deep-tissue blood flow regimes. Future work will focus on evaluating the model across a broader range of physiological perturbations, and implementing real-time processing for functional and clinical applications.

## V. Conclusion

We have presented a deep learning framework that estimates blood flow directly from raw speckle intensity measurements in DCS and LSCI, bypassing the autocorrelation computation on which both conventional and existing ML-based methods depend. Since autocorrelation estimates become increasingly noisy as the acquisition time shortens, this step is a key limitation of laser speckle-based blood flow imaging systems in achieving high temporal resolution. Therefore, learning the mapping from intensity to flow provides a feasible way to avoid it. In both phantom and *in vivo* human experiments, the proposed model discriminated perturbation states from baseline at acquisition times as short as 2 ms, where AC-based estimates failed to distinguish, and it yielded a higher SNR across all *T*_*daq*_ values and subject cohorts. These results suggest that a substantial portion of the information needed for flow estimation is retained in short-duration raw intensity data but is challenging to obtain through autocorrelation. Millisecond-scale flow estimation could therefore enable the study of rapid microvascular dynamics and fast neurovascular responses, that current optical methods struggle to resolve. Validation across a wider range of tissue types and physiological conditions along with the incorporation of noise in the training data could possibly improve the SNR of the flow estimates from the model and pave way for a broader adoption.

## Acknowledgment

This work was funded by I-Hub Foundation IIT Kharagpur AI4 (RD/0123-IHUB010-001), Wadhwani Research Centre of Bioengineering, Indian Institute of Technology Bombay (DO/2025-WRCB002-108) and Technology Innovation Hub, Indian Institute of Technology Bombay (RD/0125-TIH0018-005).

We thank all the participants for their time and contribution in this study.

